# Zb-SClear enables whole-mount three-dimensional imaging of adult zebrafish spinal cord regeneration

**DOI:** 10.64898/2026.12.14.773000

**Authors:** Julie Uveira, Ava Aria, Miles Dryden, Nicolas P. Noel, Valentina Cigliola

## Abstract

Unlike mammals, adult zebrafish regenerate their spinal cord and recover motor function after injury. Studying this process requires imaging approaches that preserve tissue architecture while enabling three-dimensional analysis of spinal cord tissue. Here, we present Zb-SClear, a rapid hydrophilic clearing protocol optimized for the adult zebrafish spinal cord. Zb-SClear employs a streamlined workflow that achieves high tissue transparency while preserving tissue morphology. The method is compatible with multiple transgenic reporter lines, whole-mount immunolabeling, EdU click chemistry, and biocytin-based axonal tracing, enabling visualization of glial, neuronal, proliferative, and vascular components of regeneration throughout the tissue depth. Using Zb-SClear, we reconstructed and quantified glial bridge formation, visualized regenerating axons across the lesion site, and analyzed vascular remodeling during regeneration. Together, Zb-SClear provides a rapid and accessible platform for whole-mount three-dimensional imaging and quantitative analysis of adult zebrafish spinal cord regeneration.

## INTRODUCTION

Spinal cord injury (SCI) in mammals results in permanent loss of sensory and motor function. In contrast, zebrafish can regenerate the spinal cord and recover motor function throughout life following complete transection ^1^. Following injury, ependymo-radial glial cells lining the central canal proliferate and generate new neurons, as well as specialized bridging glia that extend processes across the lesion site to form a bridge between the severed stumps ^2–5^. In parallel, severed axons elongate across the lesion site, aided by a permissive extracellular matrix ^1,6–8^, and the vascular network is progressively re-established within 8–10 weeks ^9,10^. Together, these coordinated cellular responses restore spinal cord anatomical continuity and promote functional recovery.

Much of our current understanding of these regenerative processes in adult zebrafish derives from two-dimensional histological analyses. In this approach, spinal cord tissue is sectioned longitudinally or transversely into thin slices for cellular and molecular characterization. While informative, tissue sectioning limits three-dimensional analysis of spatial relationships among neurons, glia, and surrounding cell types. In addition, serial sectioning is labor-intensive, time-consuming, and difficult to scale for whole-tissue reconstruction. These limitations are particularly restrictive in SC regeneration studies, where features such as glial bridge morphology, the spatial distribution of proliferating progenitor cells, regenerating axon trajectories, and vascular network organization are difficult to reconstruct accurately from two-dimensional sections. Consequently, key aspects of how the adult zebrafish spinal cord regenerates in three dimensions remain poorly understood.

Optical tissue clearing has emerged as a powerful approach for visualizing intact tissues in three dimensions ^11,12^. Existing clearing methods generally fall into three categories: hydrophobic (organic solvent-based) methods, such as iDISCO ^13,14^, FluoClearBABB ^15^, and PEGASOS ^16^; hydrophilic (aqueous-based) methods, including Scale ^17^, CUBIC ^18^, and SeeDB2 ^19^; and hydrogel-embedding approaches, such as CLARITY ^20^, and PACT-PARS ^21^. Solvent-based methods provide rapid clearing but often quench endogenous fluorescence and induce tissue shrinkage. Hydrogel-based techniques preserve tissue structure but require prolonged processing times, specialized equipment, and complex workflows that limit routine use. DEEP-Clear combines organic solvent–based and hydrophilic clearing strategies and has been applied to multiple species, including larval and juvenile zebrafish ^22^. Among these approaches, hydrophilic clearing methods have been successfully applied to adult zebrafish spinal cord tissue ^23^. However, existing protocols rely on multiple solutions and long incubation times, requiring up to four days for clearing alone and several weeks when combined with staining procedures. Although these methods enable three-dimensional visualization of intact tissues, imaging larger specimens often benefits from specialized instrumentation, such as light-sheet microscopy, which may limit accessibility for routine applications.

Here, we present Zb-SClear, a rapid and robust hydrophilic clearing protocol adapted from the DEEP-Clear strategy and optimized for three-dimensional imaging of the adult zebrafish spinal cord during homeostasis and regeneration. Zb-SClear achieves uniform tissue transparency in as little as four hours using a single-step Urea–THEED–Triton solution that is free of sorbitol and glycerol, reducing solution viscosity and simplifying the clearing workflow. This streamlined formulation enables rapid clearing, preserves tissue morphology and endogenous fluorescence, and supports whole-mount immunolabeling, EdU click chemistry, and biocytin-based axon tracing. In addition, we demonstrate the compatibility of Zb-SClear with quantitative volumetric analyses of glial bridge formation and vascular organization during regeneration. Together, Zb-SClear offers a fast, accessible method for three-dimensional structural and molecular analysis of the adult zebrafish spinal cord.

## RESULTS

### Zb-SClear achieves high tissue transparency

Zb-SClear is a rapid tissue-clearing protocol adapted for adult zebrafish spinal cord that achieves high optical transparency preserving tissue size and morphology. Adult zebrafish (3–12 months old, EK strain) were euthanized by tricaine immersion and fixed overnight in 4% paraformaldehyde (PFA) at 4 °C with gentle agitation. Following fixation, spinal cords were carefully dissected to isolate defined segments while maintaining tissue integrity and overall morphology **(Fig. 1a)**. Clearing was performed according to the workflow illustrated in **Fig. 1b**. Briefly, fixed samples were washed three times in phosphate-buffered saline (PBS) for 5 minutes per wash to remove residual fixative. To permeabilize the tissue and extract excess lipids, samples were incubated overnight in acetone at -20 °C. Following acetone treatment, samples were washed three times in PBS to remove residual solvent. To reduce endogenous pigmentation that can limit light penetration and imaging depth, we included a brief bleaching step for 20 minutes at room temperature. Samples were then washed three times in PBS, 5 minutes per wash, before incubation in the clearing solution. Clearing was achieved by incubation in a hydrophilic solution for 4 hours at 37 °C, resulting in optically transparent tissue suitable for volumetric confocal imaging **(Fig. 1b)**.

**Fig. 1.**
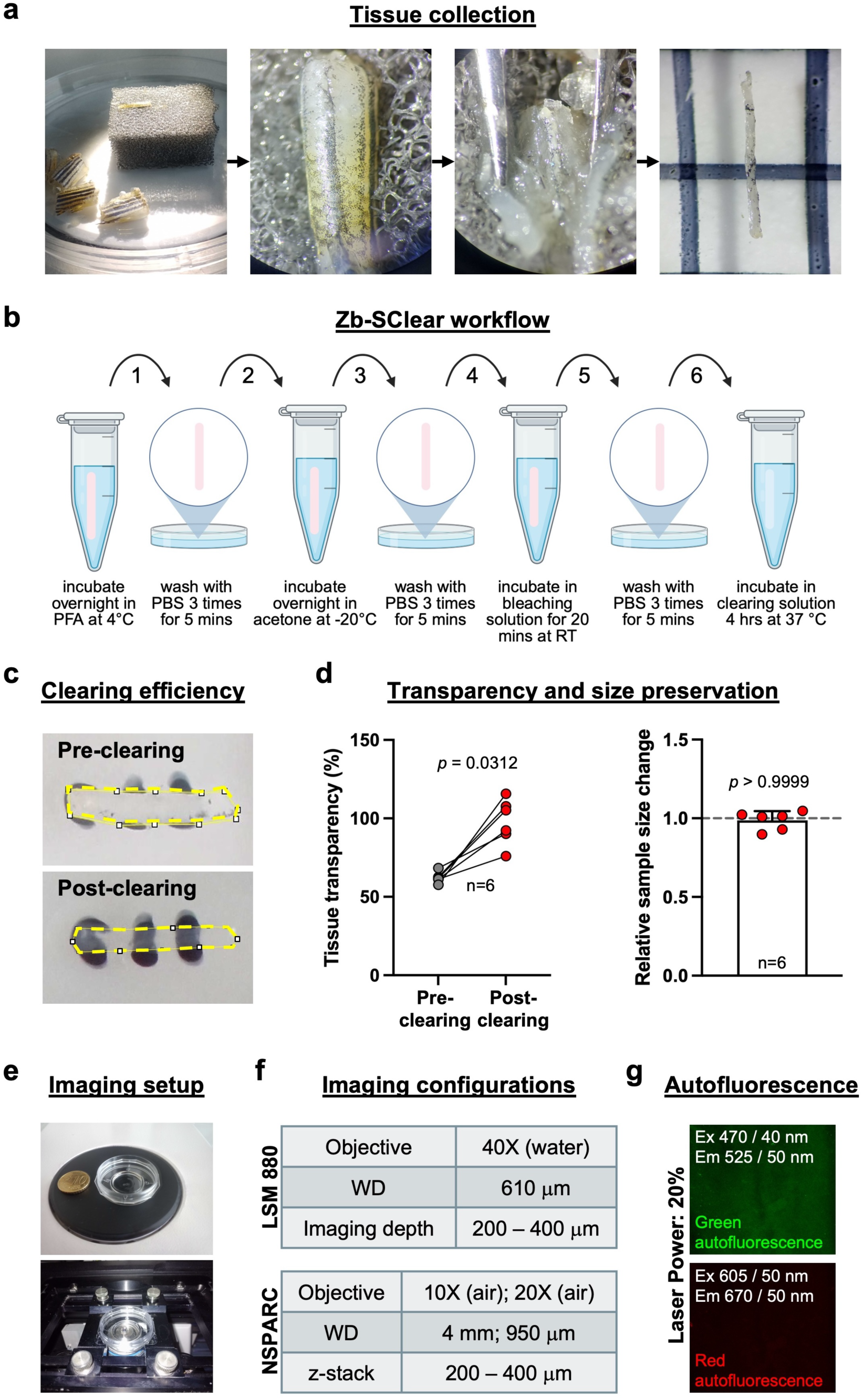
Zb-SClear workflow and validation for optical clearing of the adult zebrafish spinal cord. **(a)** Representative images illustrating dissection, isolation, and preparation of intact, adult zebrafish spinal cords for downstream processing. **(b)** Schematic overview of the Zb-SClear pipeline. Spinal cords were fixed in 4% paraformaldehyde, subjected to overnight acetone incubation at −20°C, bleached to remove pigmentation, and incubated in a single hydrophilic clearing solution to achieve optical transparency within a few hours. **(c)** Representative images of spinal cord before and after clearing, showing increased transparency while preserving tissue integrity. **(d)** Left: Quantification of tissue transparency before and after clearing, demonstrating a robust increase in optical clarity. Right: Quantification of relative sample size change following clearing, indicating minimal tissue shrinkage following clearing. **(e)** Sample mounting setup used for confocal imaging of cleared spinal cords. **(f)** Summary of the confocal imaging configurations used for volumetric imaging, including objective magnification, working distance (WD), and acquisition depth. Detailed acquisition parameters are provided in **Supplementary Table 1**. **(g)** Representative images assessing tissue autofluorescence in cleared spinal cords across excitation/emission channels, demonstrating low background signal following clearing. Statistical significance in **(d)** was assessed using a two-sided Wilcoxon signed-rank test.

To quantitatively assess optical transparency, we imaged a background grid through the samples before and after clearing **(Fig. 1c and Supplementary Fig. 1a)**. Prior to clearing, the grid pattern was largely obscured by light scattering, whereas following clearing the grid became clearly visible, reflecting improved light transmission through the tissue. We next quantified this effect by measuring grayscale intensity profiles across defined regions of interest (n = 6 samples). In uncleared tissues, intensity values were relatively uniform due to scattering, whereas cleared samples exhibited pronounced intensity fluctuations corresponding to the underlying grid pattern, reflecting enhanced optical clarity **(Supplementary Fig. 1a and 1b)**. Quantification across all samples revealed a marked increase in tissue transparency following clearing compared to pre-clearing conditions, with no significant change in two-dimensional sample size **(Fig. 1d)**. To further assess tissue preservation in three dimensions, we used two-photon microscopy, which enabled volumetric imaging of the same spinal cords before clearing despite their limited optical transparency. Paired three-dimensional analysis in Imaris revealed no significant change in tissue volume following clearing (n = 3; *p* > 0.9999; **Supplementary Fig. 2a–c**). To evaluate preservation of internal tissue architecture, we compared transverse sections of cleared and uncleared spinal cords stained for GFAP and acetylated α-tubulin **(Supplementary Fig. 2d)**. Cleared spinal cords retained recognizable anatomical features, including the central canal, overall spinal cord shape, and glial and axonal organization, supporting preservation of key internal structures following Zb-SClear treatment.

We next assessed whether Zb-SClear could be extended to intact trunk tissue containing muscle and bone **(Supplementary Fig. 2e)**. To improve optical access in these non-dissected samples, we incorporated EDTA and collagenase treatments to promote decalcification and extracellular matrix digestion, respectively. The highest concentrations tested were 0.5 M EDTA and 3 mg/mL collagenase. The 3- and 7-day treatments increased optical transparency, as assessed by background-grid imaging, although these changes did not reach statistical significance. Neither treatment resulted in statistically significant changes in sample size **(Supplementary Fig. 2e–f)**. Confocal imaging of intact trunk preparations from *Tg(gfap:EGFP)* zebrafish revealed detectable EGFP-labeled glial structures following both treatments, although image quality remained variable compared with isolated spinal cords **(Supplementary Fig. 2g)**. Together, these findings suggest that additional EDTA and collagenase treatment can improve optical accessibility in intact trunk preparations, although further optimization of sample preparation and imaging conditions may be required for high-quality volumetric imaging.

Three-dimensional imaging of cleared tissue was performed using laser scanning confocal microscopy with 10X air, 20X water- or air-immersion, or 40X water-immersion objectives, depending on the experimental application. Volumetric acquisitions extended to approximately 400 µm in depth, with acquisition parameters adjusted according to the objective and imaging requirements **(Fig. 1f and Table S1)**. Autofluorescence was evaluated using standard excitation/emission filter sets (Ex 470/40 nm, Em 525/50 nm; Ex 605/50 nm, Em 670/50 nm), demonstrating the suitability of cleared tissue for fluorescence-based imaging **(Fig. 1g)**.

### Zb-SClear preserves endogenous fluorescence in adult zebrafish spinal cord

To determine if Zb-SClear preserves endogenous fluorescence, we applied the protocol to multiple transgenic zebrafish reporter lines, including *Tg(olig2:EGFP)*, *Tg(gfap:H2A-mCherry)*, *Tg(vsx1:EGFP)*, *Tg(fli1:EGFP)* and *Tg(huC:mCherry)*, which label cells of the oligodendrocyte/motor neuron lineage, glial cells, V2 interneurons, endothelial cells and neuronal populations, respectively. In all lines, cleared spinal cords exhibited high optical transparency while maintaining robust fluorescence intensity and fine morphological detail **(Fig. 2a and Supplementary Videos 1–5)**. Confocal z-stack imaging revealed well-preserved labeling of *olig2*:EGFP^+^ cells, *gfap:*H2A-mCherry*^+^* glial nuclei, *vsx1*:EGFP^+^ interneurons, *huC:*mCherry^+^ neurons and the spinal vasculature labeled by *fli1*:EGFP throughout the tissue depth, indicating efficient preservation of fluorescent proteins following clearing. Fluorescent reporter signals were clearly resolved from background fluorescence throughout the tissue depth, allowing unambiguous visualization of labeled cell populations after clearing **(Fig. 2a)**.

**Fig. 2.**
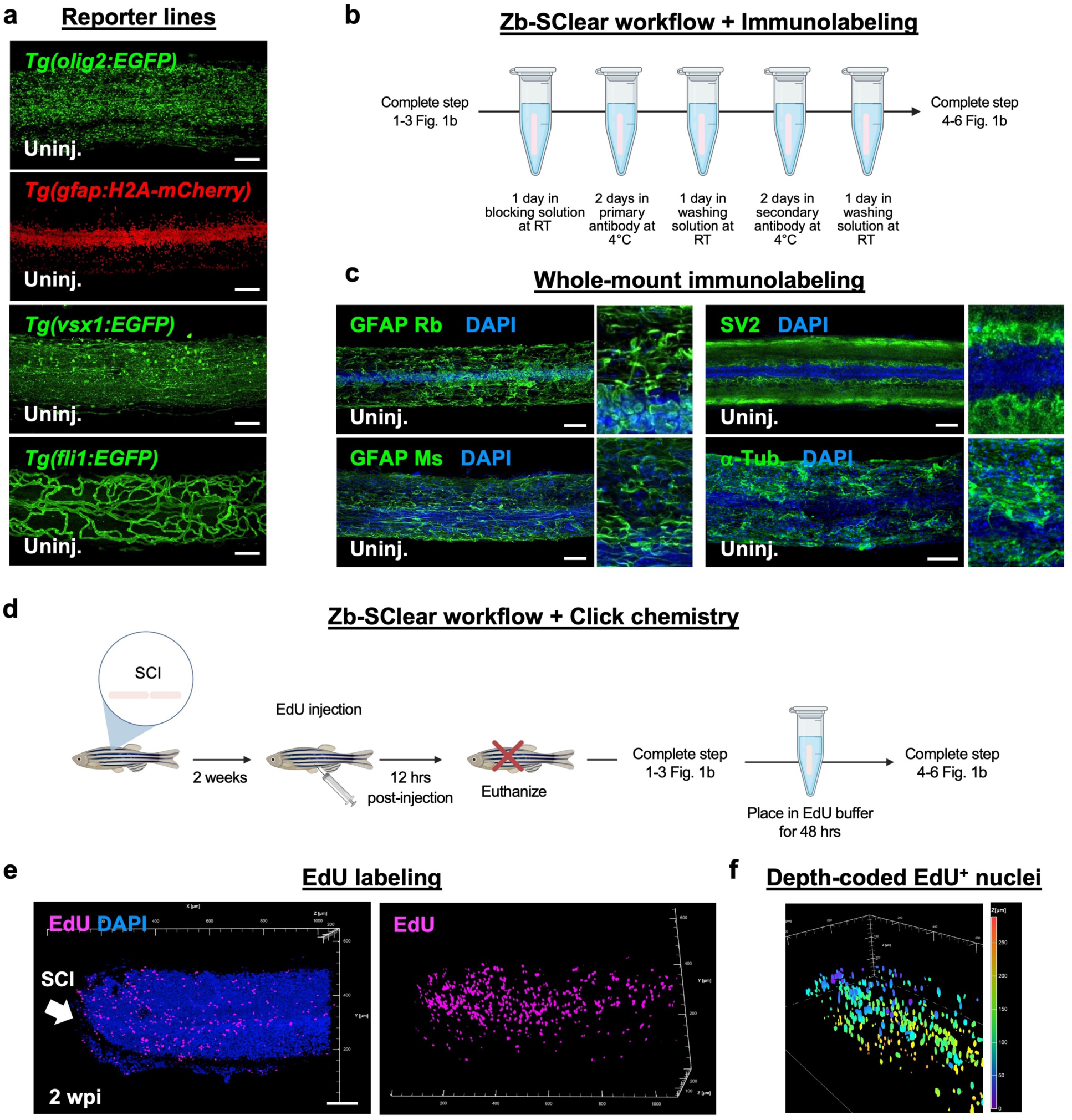
Optical clearing enables three-dimensional visualization of zebrafish spinal cord cells across reporters, immunolabeling, and click chemistry. **(a)** Maximum-intensity projections of cleared, uninjured adult spinal cords from transgenic zebrafish lines: *Tg(olig2:EGFP)*, labeling cells of the oligodendrocyte/motor neuron lineage; *Tg(gfap:H2A-mCherry)*, labeling nuclei of glial cells; *Tg(vsx1:EGFP)*, labeling V2 interneurons; and *Tg(fli1:EGFP)*, labeling endothelial cells and visualizing the spinal cord vasculature. **(b)** Diagram showing workflow for Zb-SClear combined with antibody staining. **(c)** Representative images of cleared, uninjured adult spinal cords stained by whole-mount immunohistochemistry. Anti-GFAP (rabbit) and anti-GFAP (mouse) antibodies label glial cells. SV2 labels presynaptic regions and acetylated α-tubulin labels axons. Robust labeling is observed throughout the depth of the cleared cord, indicating preserved antigen and efficient antibody penetration. **(d)** Diagram showing workflow for Zb-SClear combined with EdU staining for detection of proliferating cells by click chemistry. **(e)** Representative volumetric image of a cleared spinal cord at 2 weeks post-injury following EdU labeling. EdU^+^ nuclei (magenta) and DAPI^+^ nuclei (blue) are shown. The injury site is indicated by the arrow. The center panel shows the isolated EdU^+^ nuclei. **(f)** Three-dimensional reconstruction of EdU^+^ nuclei from the same sample. Colors indicate depth within the tissue volume. Scale bars in **(a)**, **(c)** and **(e)**, 100 µm.

To quantitatively assess endogenous fluorescence preservation, we measured EGFP intensity in matched superficial regions (30–50 µm depth) of *Tg(fli1:EGFP)* spinal cords before and after Zb-SClear treatment using identical acquisition settings. Fluorescence remained readily detectable following clearing, with mean intensities of 7.1 before and 19.4 after treatment across three independent spinal cords. The increased measured fluorescence intensity likely reflects improved optical transparency and reduced light scattering rather than an increase in intrinsic fluorophore fluorescence. These results support preservation of endogenous EGFP fluorescence following Zb-SClear treatment **(Supplementary Fig. 2h)**. To quantitatively assess fluorescence signal quality following Zb-SClear, we measured the signal-to-background ratio of endogenous EGFP fluorescence in *Tg(fli1:EGFP)* spinal cords. Mean fluorescence intensity was quantified in three signal and three adjacent background regions of interest (ROIs) per spinal cord. Across three independent spinal cords, the mean signal-to-background ratio was 15.0, demonstrating a high contrast between endogenous EGFP fluorescence and tissue background following clearing **(Supplementary Fig. 2i)**.

Because injured spinal cords are highly fragile during early regeneration, particularly at 1 week post-injury (1 wpi) when the severed spinal cord stumps become physically separated during tissue collection, we next evaluated whether agarose embedding could improve tissue stability during processing. Embedding samples in 3% low-melting-point agarose prepared in distilled water stabilized the tissue during processing and preserved overall morphology **(Supplementary Fig. 2j)**. Importantly, fluorescence intensity and fine cellular morphology in spinal cords of *Tg(gfap:EGFP)* zebrafish were comparable between agarose embedded and non-embedded conditions under uninjured states, indicating that agarose embedding does not adversely affect reporter signal preservation **(Supplementary Fig. 2k, left panel).**

To provide additional context for evaluating Zb-SClear, we assessed Scale, an established hydrophilic clearing method previously applied to adult zebrafish spinal cord tissue ^23^. We assessed tissue transparency, relative sample size, and endogenous EGFP fluorescence using the same quantitative approaches employed for Zb-SClear **(Supplementary Fig. 2l–o)**. Scale treatment improved optical transparency without a statistically significant change in relative sample size (*p* = 0.2500; **Supplementary Figure 2l, m**). Endogenous EGFP fluorescence remained readily detectable in *Tg(fli1:EGFP)* spinal cords following Scale treatment, with a mean signal-to-background ratio of approximately 15 **(Supplementary Figure 2o)**. Mean EGFP fluorescence intensity did not differ significantly between pre- and post-clearing measurements (*p* = 0.1250; **Supplementary Figure 2n**). Together, these findings demonstrate that both Scale and Zb-SClear are effective approaches for clearing adult zebrafish spinal cord tissue while supporting endogenous fluorescence detection, with Zb-SClear offering a shorter clearing time and a streamlined workflow.

### Zebrafish spinal cord optical clearing is compatible with antibody staining

To assess whether Zb-SClear is compatible with whole-mount immunolabeling, we performed antibody staining on adult zebrafish spinal cords prior to clearing. Following the acetone incubation step and PBS washes **(Fig. 1b)**, samples were incubated in blocking solution for 1 day at room temperature, followed by primary antibody incubation for 2 days at 4 °C, washing, and secondary antibody incubation for 2 days at 4 °C with gentle agitation before a final washing step **(Fig. 2b)**. Samples were then processed for bleaching and clearing. We tested antibodies against synaptic vesicle protein 2 (SV2), glial fibrillary acidic protein (GFAP; rabbit or mouse), and acetylated α-tubulin in uninjured spinal cord tissue. Whole-mount immunostaining followed by clearing produced strong and uniform labeling across the imaged tissue depth **(Fig. 2c and Supplementary Video 6)**. SV2 and GFAP labeling were compatible with the complete Zb-SClear workflow, including acetone treatment, whereas acetylated α-tubulin labeling was only detected when the acetone step was omitted, indicating that antibody compatibility can depend on the target antigen and may require optimization of the acetone treatment. Confocal imaging enabled visualization of synaptic structures (SV2), glial populations (GFAP), and the axonal cytoskeleton (acetylated α-tubulin). Together, these results demonstrate that Zb-SClear is compatible with whole-mount immunolabeling, although individual antibodies may require optimization of the clearing workflow.

### Zb-SClear is compatible with EdU click chemistry

We next assessed the compatibility of Zb-SClear with click-chemistry–based detection of 5-ethynyl-2′-deoxyuridine (EdU), a widely used marker of S-phase entry. EdU was injected intraperitoneally at 2 wpi and samples were collected 12 hours later. Following the acetone step, samples were incubated in EdU buffer for 48 hours and then processed for bleaching and clearing **(Fig. 2d)**. Robust nuclear EdU labeling was consistently detected in cleared spinal cords at 2 wpi, with EdU^+^ nuclei distributed throughout the tissue volume and exhibiting high signal-to-noise ratios **(Fig. 2e)**. Confocal z-stack imaging and three-dimensional reconstructions revealed EdU^+^ nuclei throughout the depth of the tissue, indicating efficient penetration of click chemistry reagents and stable fluorophore retention following clearing **(Fig. 2e–f and Supplementary Video 7)**. We next examined whether agarose embedding influences detection of proliferative responses following injury. EdU labeling at 1 wpi revealed similar distributions of proliferating cells in agarose-embedded and non-embedded samples **(Supplementary Fig. 2k, right panel)**. Together, these results demonstrate that Zb-SClear is fully compatible with click-chemistry–based proliferation assays and enables high-resolution three-dimensional visualization of proliferating cells in the regenerating zebrafish spinal cord.

### 3D reconstruction enables quantitative analysis of glial bridge regeneration

We next leveraged the Zb-SClear protocol to visualize glial bridge formation in spinal cords from *Tg(gfap:EGFP)* zebrafish. Volumetric confocal imaging of uninjured spinal cords and regenerating tissue at 2 and 4 wpi revealed progressive formation of a GFAP^+^ bridge spanning the lesion site over time **(Fig. 3a and Supplementary Video 8)**. At 2 wpi, GFAP^+^ processes extended between the rostral and caudal spinal cord stumps, forming an initial bridge structure, which became thicker and more continuous by 4 wpi. To capture the full spatial organization of regenerating tissue, cleared spinal cords were imaged volumetrically and reconstructed in three dimensions **(Fig. 3b and Supplementary Fig. 3a)**. This approach preserved the continuity of GFAP^+^ tissue across the lesion and enabled the injury region and surrounding spinal cord to be analyzed as a single anatomical unit. Reconstructed volumes were segmented into GFAP^+^ uninjured tissue and GFAP^+^ regenerated tissue within the lesion site, including the glial bridge. These reconstructions provided a comprehensive view of the geometry of regenerated tissue along the rostro–caudal axis. To quantitatively assess regeneration, we implemented a volumetric analysis strategy based on the reconstructed datasets **(Fig. 3c)**. Because the length of regenerated tissue varies among animals depending on the separation between spinal cord stumps following transection, this distance was first estimated using two-dimensional images acquired at 1 wpi. Analysis of 29 independent samples revealed an average stump separation of approximately 256 µm, which was subsequently used as a standardized region of interest for volumetric measurements. Within each reconstructed spinal cord, the injury site was defined as the region of minimal spinal cord thickness, and a 256 µm segment centered on this location was used to quantify regenerated GFAP^+^ tissue. Regeneration was calculated as the ratio between the volume of GFAP^+^ regenerated tissue within this segment and the volume of GFAP^+^ tissue measured in an equivalent 256 µm segment of uninjured spinal cord rostral to the lesion, expressed as a percentage **(Fig. 3c)**. Both diameter- and volume-based measurements showed an increase in mean glial bridge regeneration from 2 to 4 wpi **(Fig. 3d)**. Volumetric measurements thus recapitulated the regenerative trend observed with diameter-based analyses while providing a three-dimensional assessment of regenerated tissue. Consistent with these observations, diameter- and volume-based measurements were positively correlated at both 2 and 4 wpi **(Supplementary Fig. 3b)**. Together, these measurements highlight the utility of Zb-SClear for quantitative three-dimensional analysis of spinal cord repair in whole-mount spinal cord preparations.

**Fig. 3.**
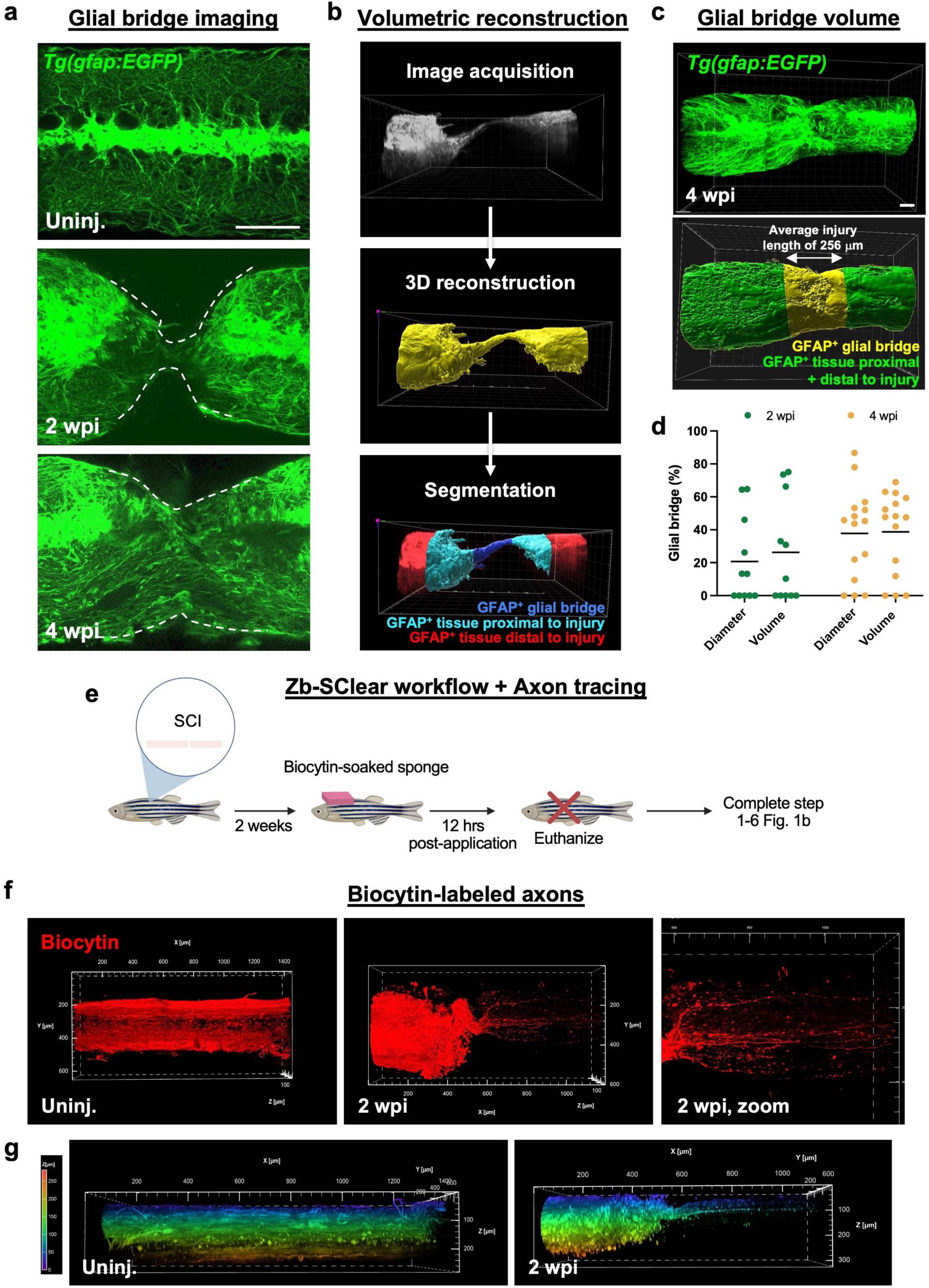
Three-dimensional analysis of glial bridge formation and visualization of regenerating axons in cleared zebrafish spinal cords. **(a)** Representative volumetric images of optically cleared *Tg(gfap:EGFP)* spinal cords under uninjured conditions and at 2 and 4 weeks post-injury (wpi). EGFP labels glial cells. Dashed lines delineate the lesion site and glial bridge region. **(b)** Workflow for volumetric reconstruction and segmentation, including image acquisition, three-dimensional reconstruction, and segmentation of GFAP^+^ tissue into regenerated bridge tissue and GFAP^+^ tissue proximal and distal to the lesion site. **(c)** Representative three-dimensional reconstruction of the glial bridge at 4 wpi, showing regenerated GFAP^+^ tissue and indicating the average lesion length (256 µm). **(d)** Quantification of glial bridge regeneration using diameter- and volume-based measurements at 2 and 4 wpi. Each dot represents an individual biological replicate, and horizontal lines indicate mean values. **(e)** Experimental schematic for biocytin-based axonal tracing. Adult zebrafish underwent spinal cord injury, followed by placement of a biocytin-soaked sponge rostral to the lesion at 2 wpi. Animals were euthanized the following day and spinal cords processed using the Zb-SClear workflow. **(f)** Representative volumetric images of biocytin-labeled axons in uninjured and injured cleared spinal cords. Regenerating axons extending across the lesion site are visible at 2 wpi. **(g)** Three-dimensional reconstruction of biocytin-labeled axonal projections in uninjured and regenerating spinal cords. Color scale indicates tissue depth. Scale bars: 100 µm in **(a)** and **(f)**; 70 µm in **(c)**.

### 3D imaging enables analysis of axonal regeneration across the lesion site

To assess the compatibility of Zb-SClear with axonal tracing approaches, we combined spinal cord transection with an anterograde tracing strategy using biocytin **(Fig. 3e)**. Adult zebrafish underwent SCI and were allowed to regenerate for 2 weeks, after which a biocytin-soaked sponge was applied rostral to the lesion site to label descending axons ^4^. Animals were euthanized the following day, and spinal cords were subsequently processed using the Zb-SClear workflow. Cleared spinal cords were imaged by confocal microscopy to visualize biocytin-labeled axonal projections. In uninjured animals, biocytin labeling revealed dense bundles of longitudinal axons spanning the spinal cord **(Fig. 3f and Supplementary Video 9)**. Following injury, regenerated axons extending across the lesion site were detected within the newly formed bridge region **(Fig. 3f)**. Three-dimensional reconstructions of cleared spinal cords enabled visualization of axonal projections throughout the tissue depth and across the lesion site **(Fig. 3g)**. Together, these findings demonstrate that Zb-SClear is compatible with biocytin-based axonal tracing and enables three-dimensional visualization of regenerating axons across the spinal cord lesion in adult zebrafish tissue.

### Zb-SClear enables quantitative mapping of the regenerating vascular network

Re-establishment of the vascular network and adequate blood supply is essential for efficient spinal cord regeneration ^9^. However, the complex three-dimensional organization of the spinal cord vasculature has historically been difficult to assess in adult zebrafish, limiting detailed morphological and quantitative analyses. We applied Zb-SClear to intact spinal cords from uninjured and 2 and 4 wpi *Tg(fli1:EGFP)* zebrafish, enabling high-resolution fluorescence imaging of the regenerating vascular network in three dimensions **(Fig. 4a and Supplementary Video 10)**. To systematically map vascular architecture, we performed semi-automated vessel segmentation using the machine learning tool Labkit available in ImageJ ^24^. Segmentation masks were manually reviewed and corrected where necessary, and skeleton pruning was performed to remove spurious branches. The resulting vascular masks were analyzed using a quantification pipeline adapted from a previously described workflow ^25^, enabling quantitative assessment of vascular area, branching point density, vessel segment length, and vessel radius **(Fig. 4b and Supplementary Fig. 3c–d).**

**Fig. 4.**
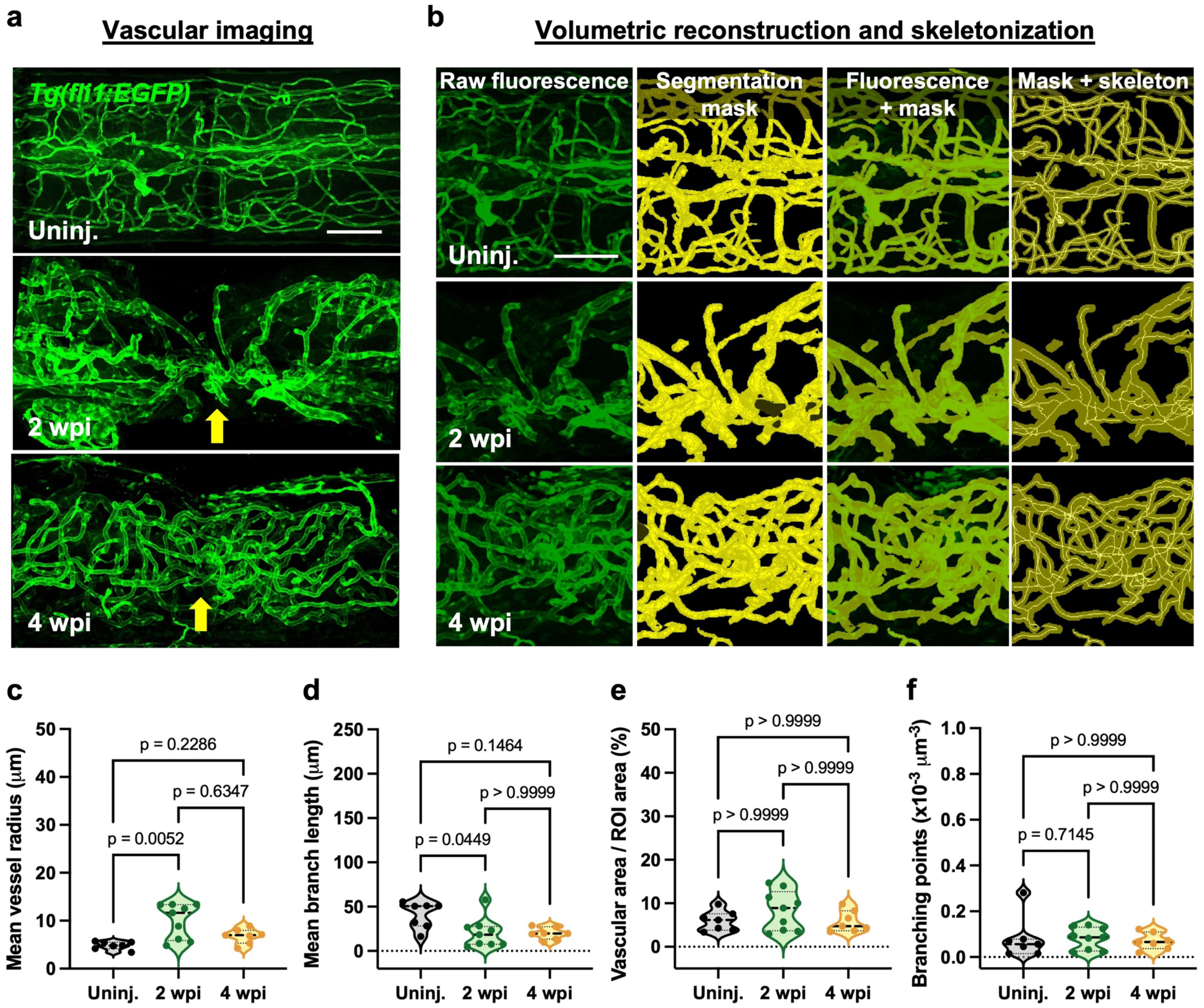
Zb-SClear enables quantitative analysis of vascular remodeling during spinal cord regeneration. **(a)** Representative volumetric confocal images of spinal cord vasculature in *Tg(fli1:EGFP)* zebrafish under uninjured conditions and at 2 and 4 weeks post-injury (wpi). Yellow arrows indicate the lesion site and regenerating vascular bridge. **(b)** Representative fluorescence images, corresponding machine learning–based vascular segmentation, and three-dimensional reconstruction and skeletonization of vascular networks in uninjured, 2 wpi, and 4 wpi spinal cords. Images illustrate the correspondence between the original fluorescence signal, segmented vessel volumes, and derived vascular skeletons. **(c–f)** Quantitative analysis of vascular architecture in uninjured spinal cords and at 2 and 4 wpi. **(c)** Mean vessel radius, **(d)** mean branch length, **(e)** vascular area normalized to region of interest (ROI) area, and **(f)** branching point density. Statistical comparisons were performed using the Kruskal–Wallis test followed by Dunn’s multiple-comparisons test. Each dot represents one biological replicate. Independent manual measurements from raw fluorescence images confirmed an increase in vessel radius at 2 wpi (**Supplementary Fig. 3e**). Scale bars in **(a)** and **(b)**, 100 µm.

Across all conditions, mean intraspinal vessel radii ranged from approximately 3 to 13 μm **(Fig. 4c)**. We observed a significant increase in mean vessel radius at 2 wpi compared to uninjured controls, indicating a transient shift in vascular caliber following injury **(Fig. 4c)**. By 4 wpi, vessel radius showed a trend toward baseline levels and was not significantly different from either uninjured controls or 2 wpi. To independently assess these findings, we performed manual radius measurements directly from raw fluorescence images without relying on automated segmentation. Although automated radius estimates were systematically higher than manual measurements, both approaches revealed increased vessel caliber at 2 wpi, supporting the conclusion that vascular enlargement was not solely attributable to potential segmentation artifacts **(Supplementary Fig. 3e)**. Mean branch length was significantly reduced at 2 wpi compared to uninjured controls and remained lower than uninjured levels at 4 wpi **(Fig. 4d)**. Vascular area and branching point density showed modest increases at 2 wpi that did not reach statistical significance **(Fig. 4e–f)**.

Together, these data indicate that SCI induces remodeling of vascular architecture characterized by increased vessel caliber, reduced branch length, and changes in vascular organization during regeneration. Overall, these findings demonstrate that combining Zb-SClear with machine learning–based vascular segmentation and complementary manual measurements enables high-resolution, quantitative three-dimensional analysis of vascular remodeling during zebrafish spinal cord regeneration.

## DISCUSSION

Optical tissue clearing has emerged as a powerful strategy for preserving tissue architecture while enabling volumetric imaging of intact biological specimens ^11,12^. Although optical clearing of the adult zebrafish spinal cord has been previously reported ^23^, existing protocols typically rely on multiple clearing and refractive index matching solutions, require extended processing times, and often employ light-sheet microscopy, limiting throughput and routine application. In this study, we adapted the DEEP-Clear strategy for whole-mount imaging of the adult zebrafish spinal cord and evaluated its compatibility with quantitative three-dimensional analyses of spinal cord regeneration ^22^. Zb-SClear achieves optical transparency within hours using a streamlined workflow, making it particularly well suited for regenerative studies requiring processing of multiple samples and time points. An additional practical advantage of Zb-SClear is its compatibility with conventional confocal microscopy, enabling volumetric imaging up to approximately 400 µm without requiring specialized light-sheet instrumentation.

Zb-SClear is compatible with diverse experimental approaches commonly used in zebrafish neuroscience. The protocol maintained detectable fluorescence across multiple transgenic reporter lines and supported whole-mount immunolabeling, click chemistry–based EdU detection and biocytin-based spinal cord axon tracing. This versatility is particularly important in the context of spinal cord regeneration, where coordinated interactions among glial cells, progenitors, axons, and vasculature must often be analyzed.

By maintaining tissue continuity, Zb-SClear enables volumetric measurements of regenerated tissue and quantitative assessment of its spatial organization, while avoiding physical sectioning artifacts and eliminating the need for subsequent alignment and reconstruction. Volumetric imaging of *Tg(gfap:EGFP)* spinal cords revealed progressive expansion of bridge tissue during regeneration, illustrating the value of preserving anatomical continuity across the lesion site. Similarly, combining Zb-SClear with biocytin-based tracing enabled visualization of regenerating axons extending through the lesion bridge. Although axonal regeneration was not quantitatively analyzed in the present study, these findings provide a foundation for future quantitative analyses of axonal growth in three dimensions.

Our results further demonstrate the utility of combining tissue clearing with computational image analysis to investigate vascular remodeling during regeneration. Previous studies have shown that zebrafish SCI induces rapid angiogenic sprouting and subsequent stabilization of immature vessels ^9^. Consistent with these findings, we observed increased vessel caliber and reduced branch length following injury. The increase in vessel caliber is also consistent with previous observations of enlarged vessels after spinal cord injury in zebrafish ^23^ and mice ^26–28^. Combining Zb-SClear with machine learning–based vessel segmentation enabled quantitative characterization of vascular architecture, while independent manual radius measurements supported the observed vascular enlargement.

Despite these advantages, several limitations remain. Although additional EDTA and collagenase treatment improved optical transparency in intact trunk preparations containing muscle and bone, imaging quality remained variable compared with isolated spinal cords. This may reflect residual light scattering and limitations imposed by the working distance and imaging depth of the confocal objectives used. Alternative imaging approaches, such as two-photon or light-sheet microscopy, or objectives with longer working distances, may improve imaging of these preparations. In addition, the acetone treatment can extract tissue lipids. This limits applications requiring preservation or quantitative analysis of native lipid components, particularly in cellular membranes and myelin. Compatibility with specific antibodies or epitopes may also require optimization of fixation, permeabilization, and staining conditions. Zb-SClear enables imaging directly in the clearing solution (RI = 1.39), as used for glial bridge and vascular analyses, whereas mineral oil (RI = 1.47) was used in selected experiments to maintain sample positioning. Residual refractive-index mismatches may affect axial resolution, particularly at greater imaging depths. Further optimization of refractive-index matching could therefore be considered for applications requiring higher axial resolution. Variability between samples also limited sensitivity for certain quantitative measurements, emphasizing the importance of developing appropriate normalization strategies. Because *Tg(fli1:EGFP)* labels endothelial cells broadly, the present analysis does not distinguish blood from lymphatic vessels; future studies using vessel-type-specific reporters will be required to determine their respective contributions to vascular remodeling following SCI.

Overall, Zb-SClear provides a rapid, accessible, and versatile platform for whole-mount three-dimensional imaging and quantitative analysis of adult zebrafish spinal cord regeneration. The method expands the experimental toolkit available for studying vertebrate spinal cord regeneration and provides a foundation for future quantitative analyses of regenerative processes.

## METHODS

### Zebrafish

All experiments were performed with male and female zebrafish from the Ekkwill (EK) strain, aged between 3 and 12 months and with an approximate length of ∼2 cm. Zebrafish were raised under standard laboratory conditions at 28.5 °C. All experiments were conducted in accordance with guidelines established by the Institutional Animal Care and Use Committee and the Institutional Biosafety Committee at Vanderbilt University (protocol M2400047), as well as French regulations for animal care, with approval from the local Animal Care and Use Committee of the Institute of Biology Valrose (Nice) and the French Ministry of Research (no. 43195-2023060312002720). The following previously published lines were used for this study: *Tg(huC:mCherry)*^29,30^*, Tg(vsx1:EGFP)*^31^*, Tg(gfap:H2A-mcherry)*^32^*, Tg(gfap:EGFP)*^33^*, Tg(olig2:EGFP)*^34^*, Tg(fli1:EGFP)* ^35^.

### Spinal cord injuries

Adult zebrafish were anesthetized in 0.02% aminobenzoic-acid-ethyl methyl-ester (MS-222, Sigma-Aldrich, Cat. No. A5040) buffered to pH 7.0. A minor incision was made using fine scissors to reveal the vertebral column by gently displacing the surrounding muscle tissue. Subsequently, the vertebral column was surgically transected midway between the brainstem and the caudal fin^1,36^. The success of the complete transection was visually verified during the surgical procedure. Zebrafish partially transected and/or showing excessive bleeding during the procedure were excluded from the analyses.

### Tissue harvest and fixation

Adult zebrafish were anesthetized in 0.02% MS-222. The trunk was transferred to a 1.5 mL microcentrifuge tube containing 1 mL of 4% paraformaldehyde (Sigma-Aldrich, Cat. No. P6148) in phosphate-buffered saline (PBS) for fixation. Samples were fixed overnight at 4 °C with gentle agitation. The following day, fixed samples were washed three times in 1X PBS for five minutes each at room temperature. The trunk was then stabilized on a sponge with the dorsal surface facing upward, and the vertebral column was exposed by making a midline incision along the dark pigmented line. Fine dissection tools were used to carefully remove surrounding muscle and bone tissue, exposing the spinal cord. Extreme care was taken to avoid damaging the injury site and associated tissue. The isolated spinal cord was gently lifted from the vertebral column using fine scissors and transferred to fresh 1X PBS for subsequent processing.

### Optical tissue clearing protocol

The Zb-SClear workflow was adapted from the previously described DEEP-Clear protocol ^22^. The procedure and reagent concentrations used are detailed below.

### Agarose embedding

When required, spinal cords were embedded in 3% low-melting-point agarose prepared in distilled water before proceeding with the steps below.

### Permeabilization and delipidation

Fixed spinal cords were incubated overnight in 100% pre-chilled acetone (Fisher Chemical, Cat. No. A18-1) at −20 °C to enhance tissue permeability and facilitate depigmentation. Comparable results were obtained by incubating samples overnight in acetone at 4 °C with gentle agitation. After incubation, samples were washed three times with 1X PBS for five minutes each at room temperature to remove residual solvent.

### Bleaching

Following acetone treatment, samples underwent bleaching to remove residual pigmentation and enhance optical transparency. A bleaching stock solution was made consisting of 100 µL of 30% hydrogen peroxide (Fisher Chemical, Cat. No. H325-500), 100 µL of 10% potassium hydroxide, and 800 µL of distilled water. Spinal cords were placed in eppendorf tubes with 200 µL of the bleaching solution and incubated for 20 minutes at room temperature. During bleaching, tubes were gently flicked and periodically opened to release accumulated gas. Samples were then washed three times in 1X PBS for at least five minutes each to remove residual reagents. Any remaining air bubbles within the tissue were removed by gentle squeezing with fine tweezers.

### Clearing

Optical clearing was performed using a hydrophilic clearing solution composed of urea (20% w/v, Sigma-Aldrich, Cat. No. U5378), THEED (10% v/v, Sigma-Aldrich, Cat. No. 140-07-8), and Triton X-100 (5% v/v, Sigma-Aldrich, Cat. No. 648462) dissolved in distilled water, with a final pH of 11. This solution can be stored at room temperature; however, the pH should be verified prior to use to ensure consistency between preparations. Samples were incubated in 200 µL of clearing solution in 1.5 mL microcentrifuge tubes at 37 °C without agitation for 4 hours. After clearing, samples were mounted directly for imaging or washed several times with PBS 1X for procedures requiring sectioning (see below).

### Clearing of intact trunk preparations

To facilitate optical clearing of trunk preparations containing muscle and bone, samples were subjected to additional EDTA (0.5 M) and collagenase (3 mg/mL) treatments for 3 or 7 days at 4 °C with gentle agitation.

### Scale clearing

Adult zebrafish spinal cords were processed using the Scale clearing protocol as previously described^23^.

### Immunohistochemistry

For immunohistochemical labeling, following PFA fixation and overnight acetone incubation as described above, spinal cords were incubated overnight at room temperature with gentle agitation in whole-mount blocking solution (WMB; 1X PBS containing 1% bovine serum albumin [BSA; (EuroMedex, Cat. No. 04-100-812-C)], 10% DMSO [Sigma-Aldrich, Cat. No. 472301], and 0.2% Triton X-100). The tubes were wrapped in foil throughout all these steps to prevent light interference. Samples were transferred to WMB containing the primary antibody and incubated for 48 hours at 4 °C with gentle agitation. Following incubation, spinal cords were transferred to washing solution (PBS containing 10% DMSO and 0.2% Triton X-100) and washed overnight with gentle agitation. Next, samples were incubated with secondary antibodies in washing solution for an additional 48 hours at 4 °C. Following secondary antibody labeling, tissues were washed again at room temperature overnight. Primary antibodies used included: rabbit anti-GFAP (Sigma-Aldrich, Cat. No. G9269, 1:200), mouse anti-GFAP (ZIRC, Cat. No. Zrf1, 1:50), mouse anti-SV2 (DSHB, Cat. No. AB2315387, 1:200), mouse anti-Acetylated-α-tubulin (Sigma-Aldrich, Cat. No. T6793, 1:1000). Secondary antibodies (Life Technologies, 1:500) were highly cross-adsorbed Alexa Fluor 488/546/594 goat anti-rabbit or anti-mouse. DAPI (Thermo Fisher Scientific, Cat. No. D3571, 1:200) was included during secondary antibody incubation for nuclear staining. For immunolabeling with anti–acetylated α-tubulin, the acetone treatment step was omitted. Bleaching and clearing were performed as described above after secondary antibody incubation. Confocal images were acquired on Zeiss LSM 880 and Nikon AX/R with NSPARC detection microscopes.

### EdU staining

Zebrafish were injected intraperitoneally with 10 μL of 10 µM EdU (Sigma-Aldrich, Cat. No. 900584) at 2 wpi. Animals were euthanized 12 hours post-injection and tissue was fixed in 4% PFA overnight at 4 °C with gentle agitation. The same tissue harvesting and fixation steps indicated above were used. After acetone treatment, samples were washed 3 times in PBS 1X, then they were incubated for 48 hours at 4 °C in EdU staining buffer containing 150 µL of 1 M Tris (pH 8.5, RPI, Cat. No. T60040), 3 µL of 1 M CuSO_4_ (Sigma-Aldrich, Cat. No. C1297), 3 µL of 2 mM Alexa Fluor 594 Azide (Thermo Fisher Scientific, Cat. No. A10270), and 150 µL of 0.5 M ascorbic acid (Sigma-Aldrich, Cat. No. A92902) prepared in PBS 1X. Samples were protected from light and gently agitated to ensure uniform labeling. Following incubation, tissues were washed in PBS 1X containing 10% DMSO and 0.2% Triton X-100 overnight at 4 °C with gentle agitation to reduce background fluorescence. Bleaching and clearing were then performed as described above.

### Biocytin tracing

For anterograde axon tracing using biocytin, adult zebrafish were anesthetized in MS-222 diluted in system water. A small dorsal incision was made using fine scissors, and the spinal cord was transected approximately 4 mm rostral to the original injury site. A Gelfoam sponge soaked in biocytin (Gelfoam, Pfizer, Cat. No. 09-0315-08; Alexa Fluor 594 Biocytin, Thermo Fisher Scientific, Cat. No. A12922) was then placed at the new lesion site. The incision was subsequently closed and sealed using Vetbond tissue adhesive (3M, Cat. No. 1469SB) ^2,37,38^. Spinal cord tissue was harvested 12 hours after biocytin application and processed for acetone treatment, bleaching, and clearing as indicated above.

### Sectioning and immunohistochemistry of cleared tissue

Cleared spinal cords were rinsed overnight in 1X PBS, then cryoprotected in 20% sucrose overnight (Sigma-Aldrich, Cat. No. S9378). Samples were embedded in gelatin (Sigma-Aldrich, Cat. No. G9391), frozen in 2-methylbutane cooled on dry ice, and cryosectioned at 16 μm (transverse). For immunofluorescence, sections were rehydrated in phosphate buffer, permeabilized with Triton X-100, and blocked for 1 hour at room temperature in BSA-blocking reagent. Sections were incubated overnight with primary antibodies diluted in blocking reagent, washed in 1X PBS, and incubated for 1 hour with secondary antibodies and DAPI. Following washes, sections were mounted using Fluoromount-G (Invitrogen, Cat. No. 00-4958-02). Primary antibodies included rabbit anti-GFAP (Sigma-Aldrich, Cat. No. G9269, 1:200) and mouse anti-acetylated-α-tubulin (Sigma-Aldrich, Cat. No. T6793, 1:1000). Secondary antibodies (Life Technologies, 1:200) were highly cross-adsorbed Alexa Fluor 488/594 goat anti-rabbit or anti-mouse. All confocal images were acquired using Nikon AX/R microscopes equipped with NSPARC detection.

### Confocal Imaging

Cleared spinal cords were mounted in glass-bottom dishes (MatTek Corporation, Cat. No. P35BC-1.5-14-C) using either the Zb-SClear clearing solution or mineral oil, depending on the experimental application. Glial bridge and vascular datasets used for quantitative three-dimensional analyses were imaged directly in the clearing solution, whereas mineral oil was used in other experiments to help maintain sample positioning during imaging. Samples were oriented along the anterior–posterior axis to enable longitudinal imaging of the spinal cord. Imaging was performed on a Nikon NSPARC or Zeiss LSM 880 microscope with 10X air, 20X air or water-immersion, or 40X water-immersion objectives, depending on the desired resolution and field of view. Z-stack acquisition depths and sampling intervals were adjusted according to the experimental application and objective, with volumetric acquisitions extending up to approximately 400 µm. As all samples were fixed prior to imaging, phototoxicity was not a concern. To minimize photobleaching during acquisition of large z-stacks, samples were protected from light before imaging, and excitation laser power and acquisition settings were optimized to limit fluorophore exposure while maintaining adequate signal detection. Acquisition parameters were kept consistent within individual experiments to allow direct comparison between conditions. Detailed acquisition parameters for each imaging experiment, including microscope, objective and numerical aperture, excitation and emission settings, laser power, detector configuration, pinhole size, XY pixel size, z-step and voxel dimensions, bit depth, scan zoom, dwell time, line integration/averaging, and acquisition software, are provided in **Supplementary Table 1**. Image stacks were processed and analyzed using Fiji (ImageJ, ImageJ v2.16.0/1.54), Nikon NIS-Elements, or Zeiss imaging software, as appropriate, including three-dimensional reconstruction, maximum-intensity projections, and quantitative image analysis.

### Two-photon imaging and volume quantification

To assess three-dimensional tissue volume preservation, the same spinal cords were imaged before and after Zb-SClear treatment using a Nikon AX-FN multiphoton microscope equipped with either a PLAN APO λD 4X objective (NA 0.2, air) or an LWD 16X water-immersion objective (NA 0.8). Excitation was performed at 920 nm, and fluorescence was collected using non-descanned GaAsP detectors with detection windows of 400–492 nm and 506–594 nm for the DAPI and GFP channels, respectively. Images were acquired using bidirectional resonant scanning with 4X line averaging. Volumetric image stacks were reconstructed and analyzed using Imaris (Oxford Instruments, version 10.2). For each sample, the spinal cord was segmented in three dimensions, and total tissue volume was quantified before and after clearing. Relative volume change was calculated by normalizing the post-clearing volume to the corresponding pre-clearing volume of the same spinal cord.

### Quantification of tissue transparency and size

To assess optical transparency, spinal cords were placed on a calibrated background grid and imaged under identical acquisition settings before and after clearing. Images were analyzed in Fiji. For each sample, grayscale intensity profiles were extracted using the “Plot Profile” function. Relative transparency (%) was calculated as 100 − (100 × mean grayscale intensity difference/255), where the difference was calculated by subtracting the grayscale intensity measured in the presence of tissue (before or after clearing) from that of the background grid without tissue, and 255 represents the maximum grayscale intensity of an 8-bit image. Increased signal contrast and closer correspondence of post-clearing profiles to the reference background pattern indicated improved optical transparency. To evaluate tissue shrinkage, the apparent size of each spinal cord was measured before and after clearing using Fiji. Tissue outlines were manually segmented from brightfield images, and total sample area was calculated using the “Measure” function following spatial calibration. Relative size change was determined by normalizing post-clearing area measurements to pre-clearing values for each sample.

### Quantification of fluorescence preservation

For quantitative assessment of fluorescence preservation, identical regions of interest (ROIs) were imaged before and after clearing using the same acquisition settings. Mean fluorescence intensity was measured in Fiji. Relative fluorescence intensity was calculated as the ratio of post-clearing to pre-clearing fluorescence intensity. Three matched ROIs were analyzed per spinal cord, and ROI measurements were averaged to obtain one value per spinal cord.

### Signal-to-background ratio analysis

Signal-to-background ratios were quantified in cleared *Tg(fli1:EGFP)* spinal cords using Fiji. Images were acquired within the superficial 50 µm of the spinal cord using a 10X objective, with 3% laser power, a scan zoom of 1.5, integration of 4, and galvanometric scanning. For each spinal cord, mean gray values were measured from three ROIs positioned within EGFP-positive structures and three ROIs of identical size positioned in adjacent regions lacking detectable EGFP signal. The mean signal intensity and mean background intensity were calculated for each spinal cord, and the signal-to-background ratio was calculated as mean signal intensity / mean background intensity.

### Quantification of tissue bridging

Glial bridge diameter was quantified from longitudinal images of cleared spinal cords using Fiji, as previously described^8,39^. Relative tissue bridging was calculated by normalizing the diameter of the regenerated glial bridge to that of an uninjured region of the same spinal cord and expressing the resulting ratio as a percentage.

To quantify the volume of the glial bridge, each z-stack was first opened in Fiji and the injury site was identified. Using the rectangle selection tool, a region of interest (ROI) was drawn around the lesion. We standardized the ROI size by selecting Edit > Selection > Specify, setting the height and width (256 X 400 µm) and ensuring that “Scaled units (microns)” was checked. After the ROI was specified, the stack was cropped using Image > Crop. To segment the glial bridge, we applied an intensity threshold by selecting Image > Adjust > Threshold. In the Threshold window, “Dark background” and “Don’t reset range” were checked, and “Auto” was used to generate an initial threshold. Before applying the threshold, we ensured that “Calculate threshold for each image” and “Black background (of binary masks)” were selected, then clicked “Apply” and “OK” to convert the stack into a binary mask. This produced a three-dimensional binary representation of the bridge. Volumetric measurements were obtained by running a custom macro (Plugins > Macros > Run > MeasureVolume.ijm), which calculated the volume of the thresholded structure in µm³ for the entire stack. To normalize regeneration across samples, the same procedure was repeated on an uninjured region of the same spinal cord. An ROI of identical size was drawn in an intact segment, cropped, thresholded, and processed with the same macro to obtain an uninjured tissue volume. The percentage of tissue regenerated was then calculated by dividing the bridge volume by the volume of uninjured tissue and multiplying by 100, giving a normalized 3D measure of tissue bridging for each sample.

### Vasculature analysis and quantification

Tissue-cleared *Tg(fli1:EGFP)* images were cropped to include 273.3 µm along the anterior-posterior axis, centered around the injury site. For uninjured samples, an area equivalent in size and location was cropped. Deep Z-stacks lacking vessel structures were excluded to mitigate effects of optical attenuation. Images were segmented using Labkit in ImageJ (v2.16.0) ^24^. Labkit was trained to perform binary discrimination, where foreground is considered the vessel wall or lumen. Gaussian blur, difference of Gaussians, Gaussian gradient magnitude, Laplacian of Gaussian, and Hessian eigenvalues were used as filters (σ = 1.0; 2.0; 4.0; 8.0). Individual classifiers were trained for each image to account for differences in noise levels between acquisitions. Resulting segmented masks underwent postprocessing using the scikit-image (version 0.22.0) Python library as follows ^40^. *binary_closing* (footprint = ball(1)) and *remove_small_holes* were used to fill small cavities within segmented vessels, with *remove_small_holes* filtering small holes under 30µm^3^. *remove_small_objects* was used to filter out spurious segmentation of noise structures, removing objects under 200 µm^3^ in volume. Full post-processing pipeline can be found on GitHub (https://github.com/CigliolaLab/vasculature-mask-cleanup/). Lastly, masks were manually corrected to ensure full removal of aberrant segmentation and filling of vessel lumens. Mean vessel radius was quantified manually by measuring vessel radii at evenly spaced intervals along each vessel. Radii measurements ranged from 20 to 35 µm apart. The quantification pipeline for branching point density, vessel density, mean branch length, and mean vessel radius was adapted from 3DVascNet V4.0 (https://github.com/HemaxiN/3DVascNet/) ^25^. Vessel masks were resampled to isotropic voxel dimensions (resolution = 1 µm^3^) using the scipy.ndimage.zoom function. Nearest-neighbor interpolation (order = 0) was applied to the binary mask, with boundary values handled using nearest-neighbor extension (mode = ‘nearest’). Resampled masks were smoothed using a 3D Gaussian filter (σ = 1 voxel), implemented with the scipy.ndimage.gaussian_filter function, and re-binarized (threshold = 0.5). This was done to avoid spurious skeletonization later in the pipeline that can arise from the resampling process. Masks were skeletonized to obtain vessel centerlines using the skeletonize_3d function from scikit-image. To minimize spurious branching, skeletons underwent iterative pruning using the Skan Python library (v0.13.1) ^41^. Terminal branches connecting an endpoint to a junction were removed if their length was less than 15 µm, while preserving junction voxels. Pruning was repeated up to 10 times, or until no additional branches met the removal criterion. Disconnected skeleton fragments containing fewer than 15 voxels were removed using 26-connectivity in 3D. SciPy version 1.17.1 was used for this pipeline ^42^. Branching point density, vessel density, and mean branch length were obtained using the 3DVascNet quantification pipeline using the smoothed mask and its skeleton.

### Statistical analyses

Statistical analyses were performed using GraphPad Prism version 11.2.0 (337). Data are presented as individual biological replicates. Statistical comparisons among multiple groups were performed using Kruskal–Wallis tests followed by Dunn’s multiple-comparisons tests. Correlations between diameter- and volume-based measurements of glial bridge regeneration were assessed using Spearman’s rank correlation analysis. Comparisons between two paired groups were performed using Wilcoxon signed-rank tests. *p*–values < 0.05 were considered statistically significant. Specific tests are indicated in the corresponding figure legends.

## Data and code availability

Custom Python codes for vasculature analyses are available at the GitHub repository: https://github.com/CigliolaLab/vasculature-mask-cleanup. Vasculature quantification script was adapted and modified from the 3DVascNet repository ^25^. All other data are available from the corresponding author upon request.

