## Supplemental materials for "Zb-SClear enables whole-mount three-dimensional imaging of adult zebrafish spinal cord regeneration"

*Correspondence: valentina.cigliola@vanderbilt.edu

**a**

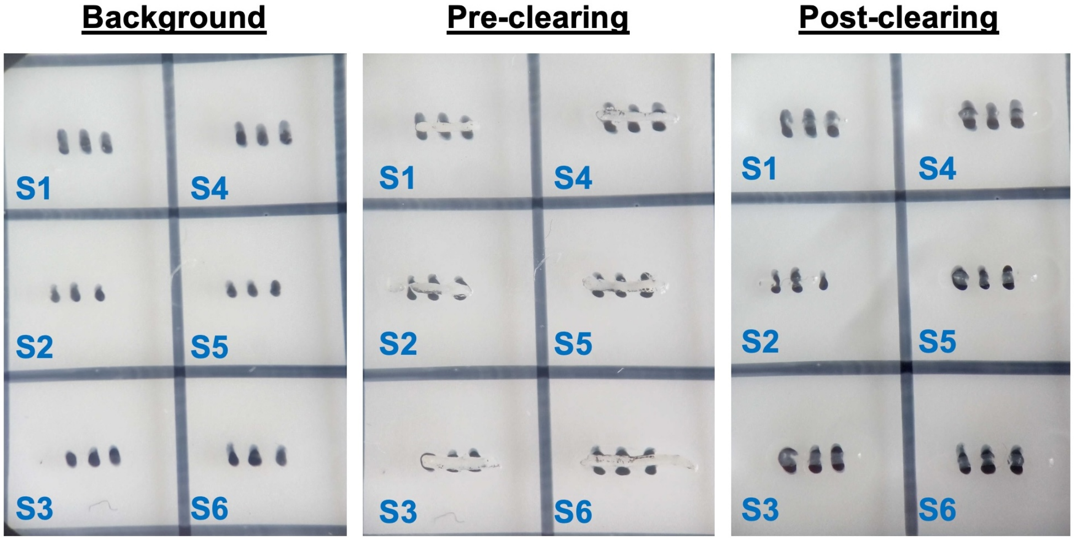

Background
S1
S4
S2
S5
S3
S6
Pre-clearing
S1
S4
S2
S5
S3
S6
Post-clearing
S1
S4
S2
S5
S3
S6


**b**

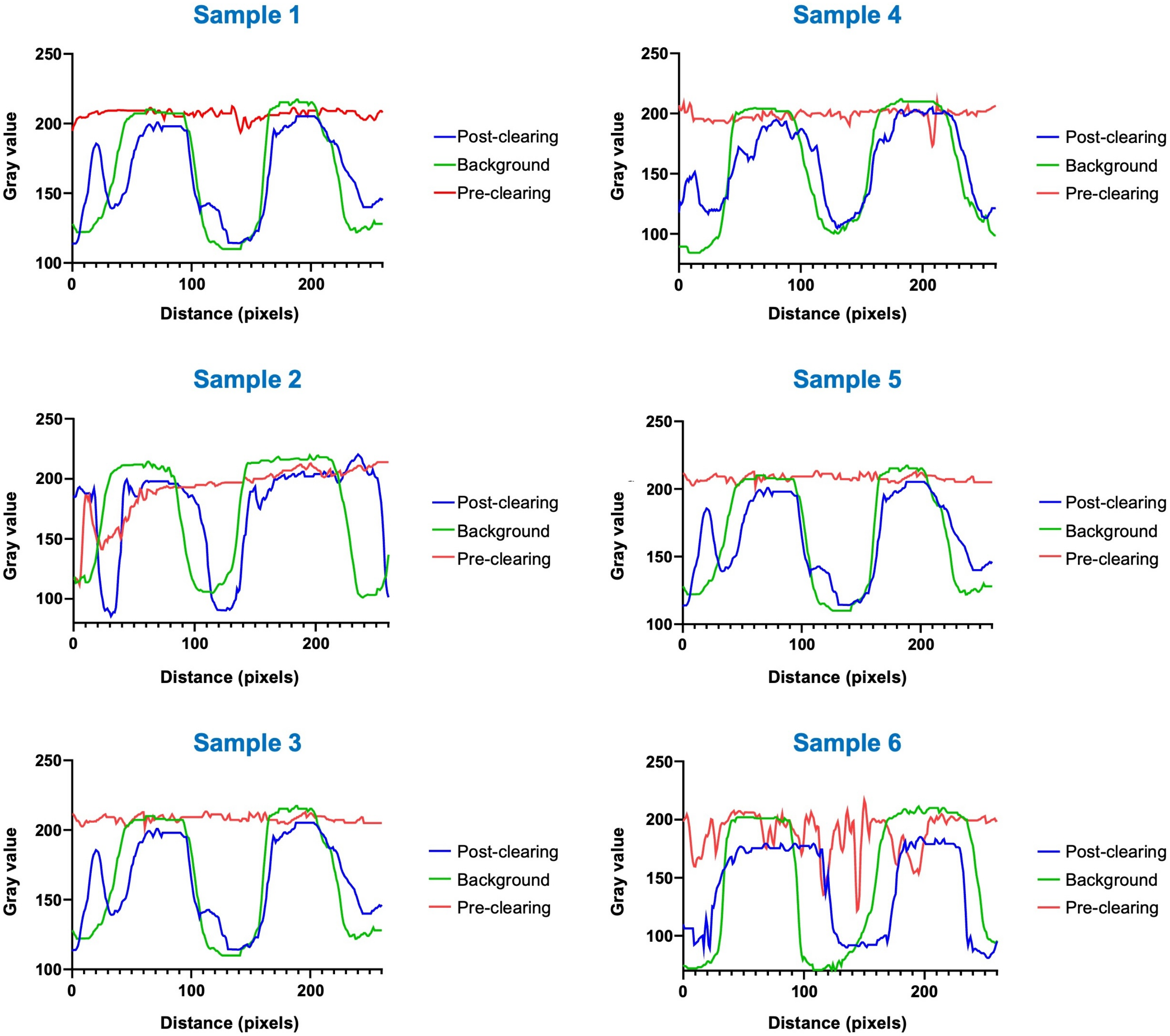

Sample 1
Gray value
250
200
150
100
0
100
200
Distance (pixels)
Post-clearing
Background
Pre-clearing
Sample 4
Gray value
250
200
150
100
0
100
200
Distance (pixels)
Post-clearing
Background
Pre-clearing
Sample 2
Gray value
250
200
150
100
0
100
200
Distance (pixels)
Post-clearing
Background
Pre-clearing
Sample 5
Gray value
250
200
150
100
0
100
200
Distance (pixels)
Post-clearing
Background
Pre-clearing
Sample 3
Gray value
250
200
150
100
0
100
200
Distance (pixels)
Post-clearing
Background
Pre-clearing
Sample 6
Gray value
250
200
150
100
0
100
200
Distance (pixels)
Post-clearing
Background
Pre-clearing

**Supplementary Fig. 1. Effect of tissue clearing on sample transparency.**

**(a)** Representative images of samples (S1–S6) before clearing (“Pre-clearing”) and after clearing (“Post-clearing”). In the absence of tissue, underlying black features are clearly visible. Prior to clearing, samples appear opaque and obscure the background. Following clearing, transparency is markedly improved, allowing visualization of the grid and printed labels beneath the samples.

**(b)** Line intensity profiles (gray value vs. distance in pixels) measured across representative regions of samples (S1-S6) before clearing (red), after clearing (blue), and from the underlying support/reference pattern (green).

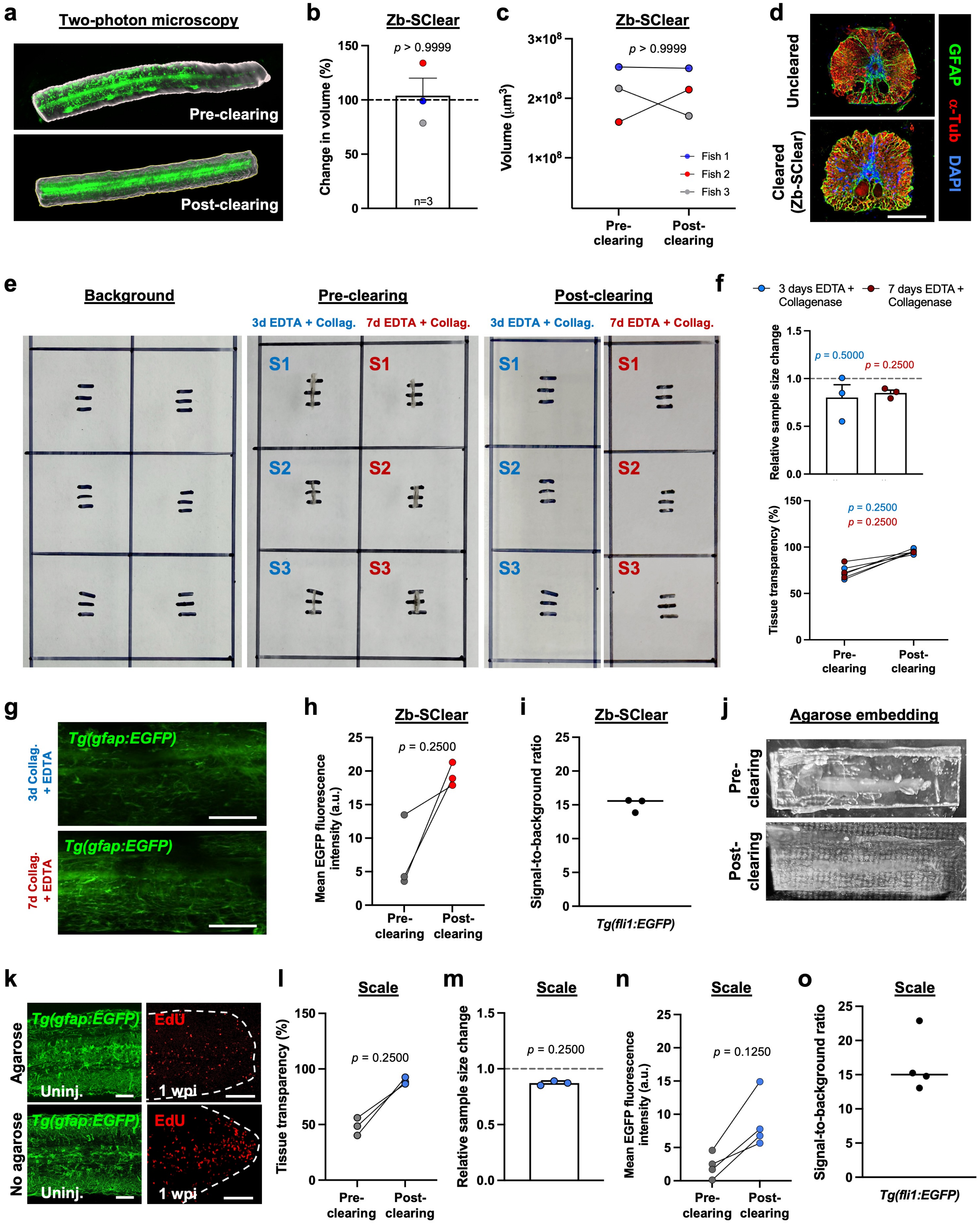

a
Two-photon microscopy
Pre-clearing
Post-clearing
b
Zb-SClear
$p$ > 0.9999
Change in volume (%)
150
100
50
0
n=3
c
Zb-SClear
$p$ > 0.9999
Volume ($\mu m^3$)
$3×10^8$
$2×10^8$
$1×10^8$
Fish 1
Fish 2
Fish 3
Pre-clearing
Post-clearing
d
Uncleared
Cleared (Zb-SClear)
GFAP α-Tub DAPI
e
Background
Pre-clearing
3d EDTA + Collag.
7d EDTA + Collag.
S1
S1
S2
S2
S3
S3
Post-clearing
3d EDTA + Collag.
7d EDTA + Collag.
S1
S1
S2
S2
S3
S3
f
3 days EDTA + Collagenase
7 days EDTA + Collagenase
Relative sample size change
1.5
1.0
0.5
0.0
$p$ = 0.5000
$p$ = 0.2500
Tissue transparency (%)
150
100
50
0
$p$ = 0.2500
$p$ = 0.2500
Pre-clearing
Post-clearing
g
3d Collag. + EDTA
*Tg(gfap:EGFP)*
7d Collag. + EDTA
*Tg(gfap:EGFP)*
h
Zb-SClear
$p$ = 0.2500
Mean EGFP fluorescence intensity (a.u.)
25
20
15
10
5
0
Pre-clearing
Post-clearing
i
Zb-SClear
Signal-to-background ratio
25
20
15
10
5
0
*Tg(fli1:EGFP)*
j
Agarose embedding
Pre-clearing
Post-clearing
k
Agarose
*Tg(gfap:EGFP)*
Uninj.
EdU
1 wpi
No agarose
*Tg(gfap:EGFP)*
Uninj.
EdU
1 wpi
l
Scale
Tissue transparency (%)
150
100
50
0
$p$ = 0.2500
Pre-clearing
Post-clearing
m
Scale
Relative sample size change
1.5
1.0
0.5
0.0
$p$ = 0.2500
n
Scale
Mean EGFP fluorescence intensity (a.u.)
25
20
15
10
5
0
$p$ = 0.1250
Pre-clearing
Post-clearing
o
Scale
Signal-to-background ratio
25
20
15
10
5
0
*Tg(fli1:EGFP)*

**Supplementary Fig. 2. Assessment of tissue volume, structural preservation, optical transparency, and endogenous fluorescence following Zb-SClear and Scale treatment.**

**(a)** Representative three-dimensional reconstructions of *Tg(gfap:EGFP)* spinal cords imaged before and after Zb-SClear treatment using two-photon microscopy.

**(b)** Quantification of relative spinal cord volume following Zb-SClear treatment, normalized to the corresponding pre-clearing volume (n = 3). The dashed line indicates 100% of the initial volume.

**(c)** Paired measurements of absolute spinal cord volume before and after Zb-SClear treatment (n = 3). Each color represents an individual spinal cord.

**(d)** Representative transverse sections of uncleared and Zb-SClear-treated spinal cords stained for GFAP (green), acetylated α-tubulin (α-Tub, red), and DAPI (blue), illustrating preservation of recognizable internal anatomical structures following clearing.

**(e)** Representative images of intact trunk preparations containing spinal cord, muscle, and bone before and after Zb-SClear treatment following 3 or 7 days of EDTA and collagenase incubation. Three independent samples (S1–S3) are shown for each condition.

**(f)** Quantification of relative sample size (top) and tissue transparency (bottom) following 3- or 7-day EDTA and collagenase treatment (n = 3 per condition). Relative sample size was normalized to pre-clearing measurements, with the dashed line indicating the initial sample size. Lines connect paired transparency measurements from individual samples.

**(g)** Representative confocal images of *Tg(gfap:EGFP)* spinal cords within intact trunk preparations following 3 or 7 days of EDTA and collagenase treatment and subsequent Zb-SClear processing, illustrating visualization of GFAP-positive glial structures.

**(h)** Paired measurements of endogenous EGFP fluorescence intensity in *Tg(fli1:EGFP)* spinal cords before and after Zb-SClear treatment (n = 3).

**(i)** Quantification of EGFP signal-to-background ratio in Zb-SClear-treated *Tg(fli1:EGFP)* spinal cords (n = 3).

**(j)** Representative images of spinal cords embedded in 3% low-melting-point agarose before and after Zb-SClear treatment, illustrating tissue stabilization during clearing.

**(k)** Representative confocal images of uninjured *Tg(gfap:EGFP)* spinal cords (green) and EdU-labeled spinal cords (red) at 1 week post-injury (1 wpi), processed with or without agarose embedding. Dashed lines delineate tissue boundaries.

**(l)** Paired measurements of tissue transparency before and after Scale clearing (n = 3).

**(m)** Quantification of relative sample size following Scale clearing, normalized to pre-clearing measurements (n = 3). The dashed line indicates the initial sample size.

**(n)** Paired measurements of endogenous EGFP fluorescence intensity in *Tg(fli1:EGFP)* spinal cords before and after Scale clearing (n = 4).

**(o)** Quantification of EGFP signal-to-background ratio in Scale-cleared *Tg(fli1:EGFP)* spinal cords (n = 4).

Individual points represent biological replicates, and lines connect paired measurements from the same sample. Statistical comparisons of paired measurements were performed using two-sided Wilcoxon signed-rank tests. Corresponding *p*-values are indicated in the graphs. Scale bars in **(d), (g),** and **(k),** 100 µm.

**a**

**3D glial bridge reconstruction**

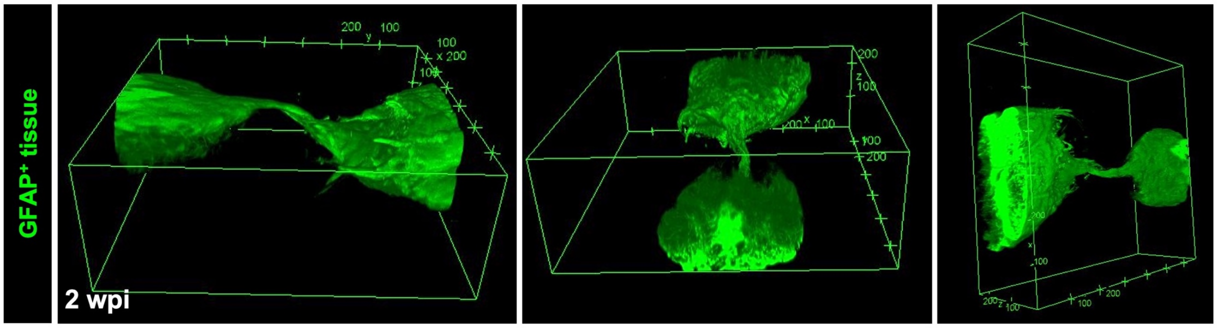


**b**

**Glial bridge diameter *vs.* volume**

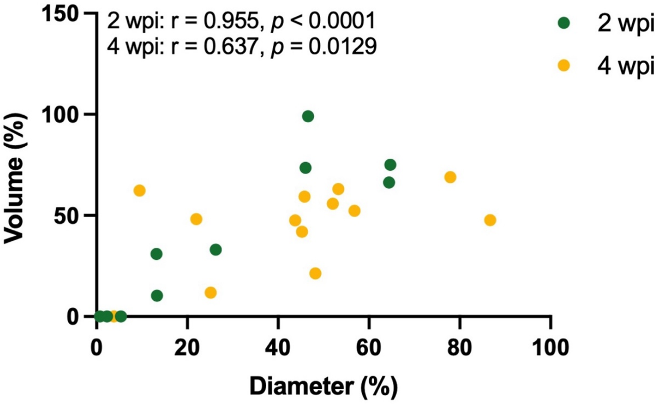


**c**

**Vasculature skeleton cross-sections**

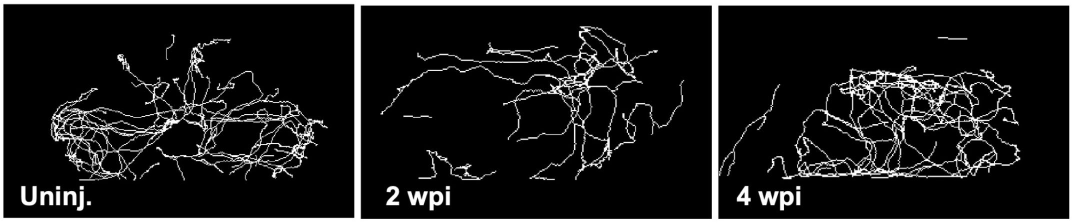


**d**

**Overlay and skeletonization – 3D rendering**

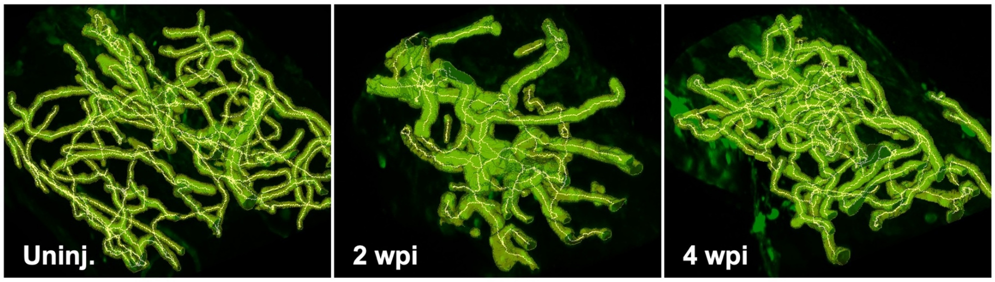


**e**

**Manual vessel radius**

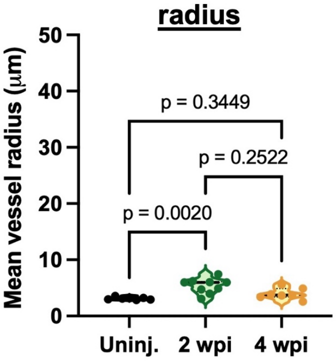

**Supplementary Fig. 3. Three-dimensional glial bridge reconstruction and validation of vascular analysis during spinal cord regeneration.**

**(a)** Representative three-dimensional reconstruction of a *Tg(gfap:EGFP)* spinal cord at 2 weeks post-injury (wpi), shown from multiple viewing angles. EGFP labels glial bridge tissue spanning the lesion site.

**(b)** Correlation between diameter-based and volume-based measurements of glial bridge regeneration at 2 wpi (green) and 4 wpi (orange). Measurements were positively correlated at both time points (Spearman correlation; 2 wpi: $r = 0.955$, $p < 0.0001$; 4 wpi: $r = 0.637$, $p = 0.0129$).

**(c)** Representative cross-sectional views of vascular skeletons generated from segmented *Tg(fli1:EGFP)* spinal cords under uninjured conditions and at 2 and 4 wpi, illustrating vascular network organization at different regenerative stages.

**(d)** Representative three-dimensional renderings showing vascular skeletons overlaid onto the corresponding fluorescence images and segmented vascular networks in uninjured, 2 wpi, and 4 wpi spinal cords of *Tg(fli1:EGFP)* zebrafish. These overlays allow visual assessment of the correspondence between segmented vessels and their derived centerlines.

**(e)** Quantification of vessel radius measured manually from raw fluorescence images in uninjured spinal cords and at 2 and 4 wpi, independently of automated segmentation. Vessel radius was significantly increased at 2 wpi compared with uninjured controls ($p = 0.0020$). Statistical comparisons were performed using the Kruskal–Wallis test followed by Dunn’s multiple-comparisons test. Each dot represents one biological replicate.

### Supplementary Video Legends

**Supplementary Video 1.** Three-dimensional reconstruction of an uninjured *Tg(olig2:EGFP)* adult zebrafish spinal cord following Zb-SClear. EGFP labels oligodendrocyte and motor neuron progenitor populations throughout the spinal cord.

**Supplementary Video 2.** Three-dimensional reconstruction of an uninjured *Tg(gfap:H2A-mCherry)* adult zebrafish spinal cord following Zb-SClear. mCherry labels glial nuclei throughout the spinal cord.

**Supplementary Video 3.** Three-dimensional reconstruction of an uninjured *Tg(vsx1:EGFP)* adult zebrafish spinal cord following Zb-SClear. EGFP labels V2 interneurons distributed throughout the spinal cord.

**Supplementary Video 4.** Three-dimensional reconstruction of an uninjured *Tg(fli1a:EGFP)* adult zebrafish spinal cord following Zb-SClear. EGFP labels the spinal cord vasculature.

**Supplementary Video 5.** Three-dimensional reconstruction of an uninjured *Tg(fli1:EGFP); Tg(huC:mCherry)* adult zebrafish spinal cord following Zb-SClear. EGFP labels vasculature and mCherry labels neuronal populations.

**Supplementary Video 6.** Three-dimensional reconstruction of an uninjured adult zebrafish spinal cord immunolabeled with anti–acetylated α-tubulin prior to clearing using Zb-SClear. Labeling reveals axonal architecture throughout the spinal cord.

**Supplementary Video 7.** Three-dimensional visualization of EdU-labeled nuclei in the rostral spinal cord stump at 2 weeks post-injury.

**Supplementary Video 8.** Three-dimensional visualization of glial bridge in *Tg(gfap:EGFP)* spinal cords at 2 weeks post-injury following Zb-SClear.

**Supplementary Video 9.** Three-dimensional visualization of biocytin-labeled axons in cleared adult zebrafish spinal cords under uninjured conditions and at 2 weeks post-injury.

**Supplementary Video 10.** Three-dimensional reconstruction of vascular remodeling in *Tg(fli1:EGFP)* spinal cords at 2 weeks post-injury following Zb-SClear.
